# Teicoplanin demonstrates comparable acute efficacy to vancomycin while better preserving gut microbiota in a murine model of *Clostridioides difficile* infection

**DOI:** 10.64898/2026.12.08.772437

**Authors:** Meng-Jia Li, Chin-Shiang Tsai, Yi-Hsin Lai, Yu-Chin Wang, Chung-Ta Lee, Yuan-Pin Hung, Yau-Sheng Tsai, Wen-Chien Ko, Pei-Jane Tsai

## Abstract

Effective treatment of *Clostridioides difficile* infection (CDI) requires suppression of the pathogen while preserving the gut microbiota that mediates colonization resistance. We compared teicoplanin (TEI) and vancomycin (VAN) in a murine CDI model and in an *ex vivo* colonization resistance model. Mice received TEI (40 mg/kg) or VAN (50 mg/kg) once daily for three days; disease severity was assessed by clinical outcomes, histopathology, serum amyloid A (SAA), and *C. difficile* burden, and gut microbiota by full-length 16S rRNA gene sequencing with PICRUSt2 functional prediction. TEI achieved efficacy comparable to VAN, with similar improvements in intestinal inflammation, systemic inflammation (SAA: TEI ∼500 *vs* untreated CDI ∼2,000 µg/mL, *P* < 0.05), histopathological damage (pathology score 5.2 *vs* 8.2, *P* < 0.05), and *C. difficile* suppression. Despite comparable clinical efficacy, TEI-treated mice retained significantly greater microbial richness than VAN-treated mice in both models (observed ASVs ∼45 *vs* ∼18 in the *ex vivo* model, *P* < 0.001; ∼29 *vs* ∼19 during active infection, *P* < 0.05), and greater phylogenetic diversity in the *ex vivo* model (Faith’s PD ∼3.4 *vs* ∼0.7, *P* < 0.01), whereas evenness-based indices did not favour TEI; Pielou evenness was in fact higher after VAN. Community structure in TEI-treated mice remained closer to that of uninfected controls. In *ex vivo* assays, cecal contents from TEI-treated mice supported markedly less *C. difficile* expansion than VAN-treated contents (*P* < 0.01). Functional prediction suggested better preservation of bile acid and short-chain fatty acid pathways with TEI. These exploratory findings warrant validation in recurrence models.

**IMPORTANCE:** Vancomycin cures most episodes of *Clostridioides difficile* infection but also strips the gut of the commensal bacteria that normally hold the organism in check, and this collateral damage is widely believed to drive the recurrences that follow up to a third of treated episodes. Fidaxomicin spares the microbiota but is unaffordable in many health systems. Teicoplanin is an inexpensive, widely available glycopeptide that has performed well in small clinical series, yet its effect on the gut ecosystem has never been characterized. Using a mouse model, we show that teicoplanin controls acute infection as effectively as vancomycin while leaving a measurably richer gut community behind, and that cecal contents from teicoplanin-treated mice resist *C. difficile* outgrowth better than contents from vancomycin-treated mice. These findings identify teicoplanin as a candidate microbiome-sparing therapy for settings where fidaxomicin is out of reach.

## INTRODUCTION

*Clostridioides difficile* infection (CDI) remains a major cause of healthcare-associated diarrhea worldwide and is associated with substantial morbidity, mortality, and healthcare costs (1, 2). The global burden of CDI continues to rise, with significant impact on patient outcomes and healthcare systems (3, 4). Despite the availability of effective antimicrobial therapies, disease recurrence remains a major clinical challenge, affecting up to 35% of patients after initial treatment (5). This high recurrence rate is largely attributed to antibiotic-induced disruption of the gut microbiota and subsequent loss of colonization resistance (6–9).

The gut microbiota plays a crucial role in preventing CDI through multiple mechanisms, including bile acid metabolism, short-chain fatty acid production, and competition for ecological niches (10). Disruption of this protective microbial community, particularly through antibiotic exposure, creates a permissive environment for *C. difficile* colonization and toxin production (11–15). Restoration of a healthy gut microbiome has therefore emerged as a key strategy for preventing CDI recurrence, as demonstrated by the clinical success of fecal microbiota transplantation (16–18). Vancomycin (VAN) remains a cornerstone therapy for CDI and demonstrates robust activity against *C. difficile* (2). However, its broad impact on Gram-positive commensal organisms may exacerbate gut dysbiosis, potentially impairing microbiota recovery following treatment and contributing to recurrence risk. Consequently, increasing attention has been directed toward antimicrobial strategies that maintain therapeutic efficacy while minimizing collateral damage to the gut ecosystem. Fidaxomicin, a narrow-spectrum antibiotic, has shown promise in this regard but remains prohibitively expensive in many healthcare settings, limiting its widespread adoption (2).

Teicoplanin (TEI) is a glycopeptide antibiotic with potent activity against Gram-positive pathogens, including *C. difficile*. Several clinical studies have reported encouraging outcomes with teicoplanin treatment for CDI. Early studies demonstrated clinical efficacy of oral TEI comparable to or exceeding that of VAN (19, 20), and more recent evidence has confirmed its utility in severe CDI (21). Notably, a prospective observational study reported a higher clinical cure rate (90.7% *vs* 79.4%) and lower recurrence rate (9.3% *vs* 34.3%) with TEI compared to VAN (22). However, the effects of TEI on gut microbial structure and microbiota-mediated colonization resistance during CDI have not been comprehensively evaluated.

In this study, we aimed to compare TEI and VAN in a well-established murine CDI model, integrating clinical, microbiological, microbiome, and *ex vivo* functional assessments to clarify their relative therapeutic and ecological effects. We hypothesized that TEI would provide comparable therapeutic efficacy to VAN while causing less disruption of gut microbiota diversity and composition.

## MATERIALS AND METHODS

### Bacterial strains and culture conditions

A toxigenic strain, *C. difficile* JIK 8284 (*tcd*A^+^, *tcd*B^+^) kindly provided by Prof. Dena Lyras (Monash University, Australia), was grown in brain heart infusion (BHI) broth (Creative Life Sciences, Taiwan) supplemented with yeast extract (5 mg/mL; MO BIO Laboratories, USA) and supplemented with L-cysteine (0.1%; Sigma-Aldrich, Germany). Cultures were incubated at 37°C under anaerobic conditions (85% N₂, 10% H₂, 5% CO₂) in an anaerobic chamber (Coy Laboratory Products, USA) for approximately 24 hours before use.

### Animal use and ethical considerations

Male C57BL/6 mice (7-8 weeks old) were obtained from the Taiwan National Laboratory Animal Center. All experimental manipulations were reviewed and approved by the Institutional Animal Care and Use Committee at National Cheng Kung University (IACUC No. 108173). Mice were housed in a barrier facility with sterile food and water provided *ad libitum*. Humane endpoints were strictly followed; mice exhibiting body weight loss exceeding 15-20% were euthanized by CO₂ inhalation or terminal anesthesia in accordance with institutional guidelines.

### Ex vivo co-culture assay

To examine antibiotic-mediated effects on the intestinal colonization resistance, mice received distilled water (H₂O, vehicle control), clindamycin (CC, 5 mg/kg), VAN (50 mg/kg), or TEI (40 mg/kg) once daily for four days by oral gavage. Cecal and colonic contents from each treatment group were collected under sterile conditions and homogenized. Each sample was then inoculated with approximately 10⁷ colony-forming units (CFUs) of *C. difficile* JIK 8284. Samples were incubated anaerobically at 37°C for 24 hours, after which aliquots were serially diluted and plated on cycloserine-cefoxitin-fructose agar (CCFA). Plates were incubated under anaerobic conditions for 48 hours, and colonies were enumerated to assess *C. difficile* survival. Cecal contents were analysed from four (H₂O) and six (CC, VAN, and TEI) mice per group, and colonic contents from three mice per group.

### Murine model of CDI

An established murine model of antibiotic-associated CDI was adapted (23). Mice received a five-day antibiotic regimen consisting of kanamycin (0.4 mg/mL), gentamicin (0.035 mg/mL), colistin (850 U/mL), metronidazole (0.215 mg/mL), and VAN (0.045 mg/mL) administered in drinking water; VAN and metronidazole were withheld during the final two days. To increase susceptibility to CDI, esomeprazole (40 mg/kg) was administered by oral gavage and CC (10 mg/kg) by intraperitoneal injection one day prior to infection. Mice were then challenged with 1 × 10⁴ spores of *C. difficile* JIK 8284 by oral gavage (Day 0). Beginning 24 h after infection (Day 1), mice were treated once daily with distilled water (untreated CDI control), VAN (50 mg/kg), or TEI (40 mg/kg) for three consecutive days. An uninfected control group (mock) received the same antibiotic pretreatment without *C. difficile* challenge. Throughout the study period, mice were monitored daily for body weight changes, stool consistency, and survival. At the end of treatment (72 hours after infection), mice were euthanized and samples including blood, feces, cecal contents, and intestinal tissues were collected for further analyses.

### Clinical and pathological assessment

Body weight was recorded daily and expressed as percentage change relative to the baseline. Stool consistency was scored to assess diarrheal severity. After sacrifice, cecal weight and colon length were measured as indicators of intestinal inflammation. Serum amyloid A (SAA) was measured using a commercial ELISA kit (Aviva Systems Biology, USA) according to the manufacturer’s instructions. For histopathological evaluation, colon tissues were fixed in 10% neutral-buffered formalin, embedded in paraffin, sectioned at 5 μm thickness, and stained with hematoxylin and eosin (H&E). A pathologist who was blinded for the therapeutic regimen would evaluate histological sections for epithelial damage, inflammatory cell infiltration, submucosal edema, and goblet cell depletion. Pathology scores were assigned based on established criteria for murine colitis (24).

### Quantification of C. difficile burden

*C. difficile* burden in cecal and fecal samples was quantified using the culture-based method. Samples were serially diluted and plated on CCFA, and anaerobically incubated at 37°C for 48 hours. Bacterial burden was expressed as CFU per gram of sample. Relative abundance of *C. difficile* was estimated from 16S rRNA sequencing data by identifying reads assigned to the *C. difficile* taxon.

### Gut microbiota analysis

Cecal contents collected in the *ex vivo* colonization resistance model and fecal samples collected 72 hours after infection in the murine CDI model were used for microbiota analysis. Microbial DNA was extracted using a commercial kit according to the manufacturer’s instructions. Full-length 16S rRNA genes (V1–V9) were amplified using universal primers and sequenced on the PacBio Sequel II platform. Raw sequencing data were processed to generate high-fidelity reads, which were denoised and inferred into amplicon sequence variants (ASVs) using the DADA2 pipeline in R. Chimeric sequences were removed, and taxonomic assignment was performed using curated reference databases. Alpha diversity metrics, including observed ASVs, Margalef and Menhinick richness, Shannon and Simpson diversity, Pielou evenness, and Faith’s phylogenetic diversity, were calculated, and beta diversity was assessed using UniFrac and Bray-Curtis distances. Community structure differences were visualized by principal coordinates analysis and tested using PERMANOVA with 999 permutations. Differential abundance analysis was performed using appropriate compositional methods with false discovery rate correction. Functional metabolic pathway prediction was performed using PICRUSt2 to infer KEGG orthologs and pathway enrichment from 16S rRNA gene data.

### Statistical analysis

Quantitative data are presented as means ± standard errors of the means (SEM). Comparisons between multiple groups were performed using one-way analysis of variance (ANOVA) followed by Tukey’s multiple comparison test. For comparisons between two groups, two-tailed Student’s t-test was used. Non-parametric data were analyzed using Kruskal-Wallis test followed by Dunn’s multiple comparison test. Survival analysis was performed using log-rank (Mantel-Cox) test. All statistical analyses were performed using GraphPad Prism version 9.0 (GraphPad Software, Boston, MA, USA) and R statistical software. A two-sided *P* value of < 0.05 was considered to be statistically significant. Bacterial burden data (CFU per gram) were analysed on the untransformed scale by one-way ANOVA; logarithmic transformation was not applied because values of zero were recorded in the untreated control group.

### Data availability

The full-length 16S rRNA gene sequencing data generated in this study have been deposited in the NCBI Sequence Read Archive under BioProject accession PRJNA1571087 (25). Cecal contents from the *ex vivo* colonization resistance model are registered under BioSample accessions SAMN64469894 to SAMN64469905 (n = 12), and fecal samples from the murine CDI model under BioSample accessions SAMN64470019 to SAMN64470032 (n = 14). All other data supporting the findings of this study are available within the article and its supplemental material.

## RESULTS

### Comparative therapeutic efficacy of TEI and VAN in murine CDI

The workflow of the murine model of CDI was demonstrated in Figure 1A. Mice were divided into four experimental groups: mock (n = 5), CDI without therapy (n = 6), CDI treated by VAN (50 mg/kg/day, n=6) or TEI (40 mg/kg/day, n=7). Following antibiotic exposure and *C. difficile* challenge, mice were treated by VAN or TEI for three consecutive days. Untreated CDI mice exhibited significant body weight loss, which was attenuated by VAN or TEI in a similar degree (Figure 1B). No mortality was observed within 72 hours after acute infection (Figure 1F). Morphological markers of intestinal inflammation, including cecal weight and colon length, were improved in both treatment groups in comparison with those in untreated mice with CDI (Figure 1C–D). Systemic inflammation, assessed by SAA levels, was significantly reduced by VAN or TEI (Figure 1E). Representative gross appearances of the resected colon and cecum are shown in Figure 1G. In addition, histopathological analysis revealed significantly lower pathology scores in both treatment groups (Figure 1H–I). These results indicate that TEI provides therapeutic efficacy comparable to VAN in this murine model of CDI.

**Figure 1.**
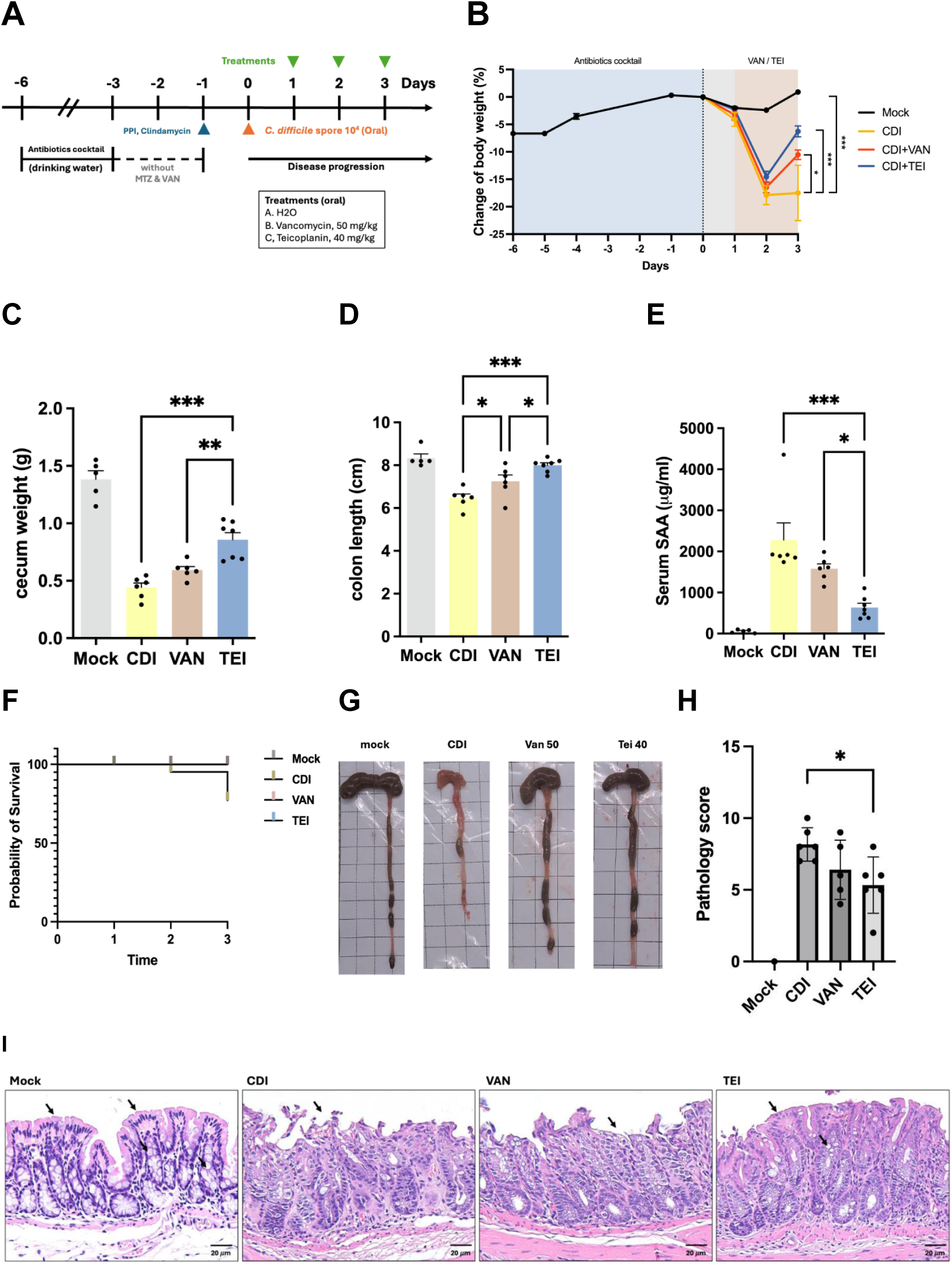
Evaluation of teicoplanin therapeutic effects in a murine model of *Clostridioides difficile* infection (CDI). (A) Schematic diagram of the experimental design for the mouse model, including antibiotic pretreatment, *C. difficile* inoculation, and oral vancomycin (VAN) or teicoplanin (TEI) therapy. (B) Daily changes in body weight (percentage relative to baseline). (C) Cecum weight at sacrifice. (D) Colon length at sacrifice. (E) Serum concentration of amyloid A (SAA) measured by ELISA. (F) Survival rates of the mice after *C. difficile* inoculation. (G) Gross images of resected colon and cecum from mice sacrificed at 72 hours after infection. (H) Pathology scores of resected colonic tissues from mice without CDI, untreated mice, and mice treated by VAN, or TEI. (I) H&E staining of the proximal colon tissue. Black arrows indicate the integrity of the epithelium and goblet cells. Experimental groups for body weight, cecal weight, colon length, and SAA: mock (n = 5), CDI (n = 6), VAN (n = 6), and TEI (n = 7). Pathology scores were evaluated in a subset of mice: mock (n = 1), CDI (n = 6), VAN (n = 5), and TEI (n = 6). Data were analyzed by the one-way ANOVA between groups, and asterisks (*) indicate statistically significant differences (\**P* < 0.05, ** *P* < 0.01, \*\*\**P* < 0.001).

### TEI treatment is associated with greater inhibition of C. difficile expansion in ex vivo assays

To assess the functional consequences of antibiotic treatment on gut microbiota, we performed *ex vivo* colonization resistance assays. Cecal and colonic contents were collected from mice treated with water (H_2_O), CC, VAN, or TEI, and challenged with *C. difficile ex vivo* (Figure 2A). For cecal content analysis, the number of mice in each group was 4, 6, 6, and 6, respectively; for colon content analysis, three mice were tested in each group. The results revealed the advantage of teicoplanin over vancomycin in maintaining intestinal colonization resistance. Cecal contents from TEI-treated mice supported significantly less *C. difficile* growth compared to VAN-treated samples (*P* < 0.01, Figure 2B). In colonic content cultures, both TEI- and VAN-treated samples showed reduced *C. difficile* recovery relative to CC-treated samples; however, the difference between TEI and VAN did not reach statistical significance (Figure 2C). Robust *C. difficile* growth was observed in CC-treated samples, confirming loss of colonization resistance following broad-spectrum antibiotic exposure. Taken together, these results suggest that TEI is associated with greater suppression of *C. difficile* expansion in intestinal contents, particularly in the cecal compartment, compared to VAN.

**Figure 2.**
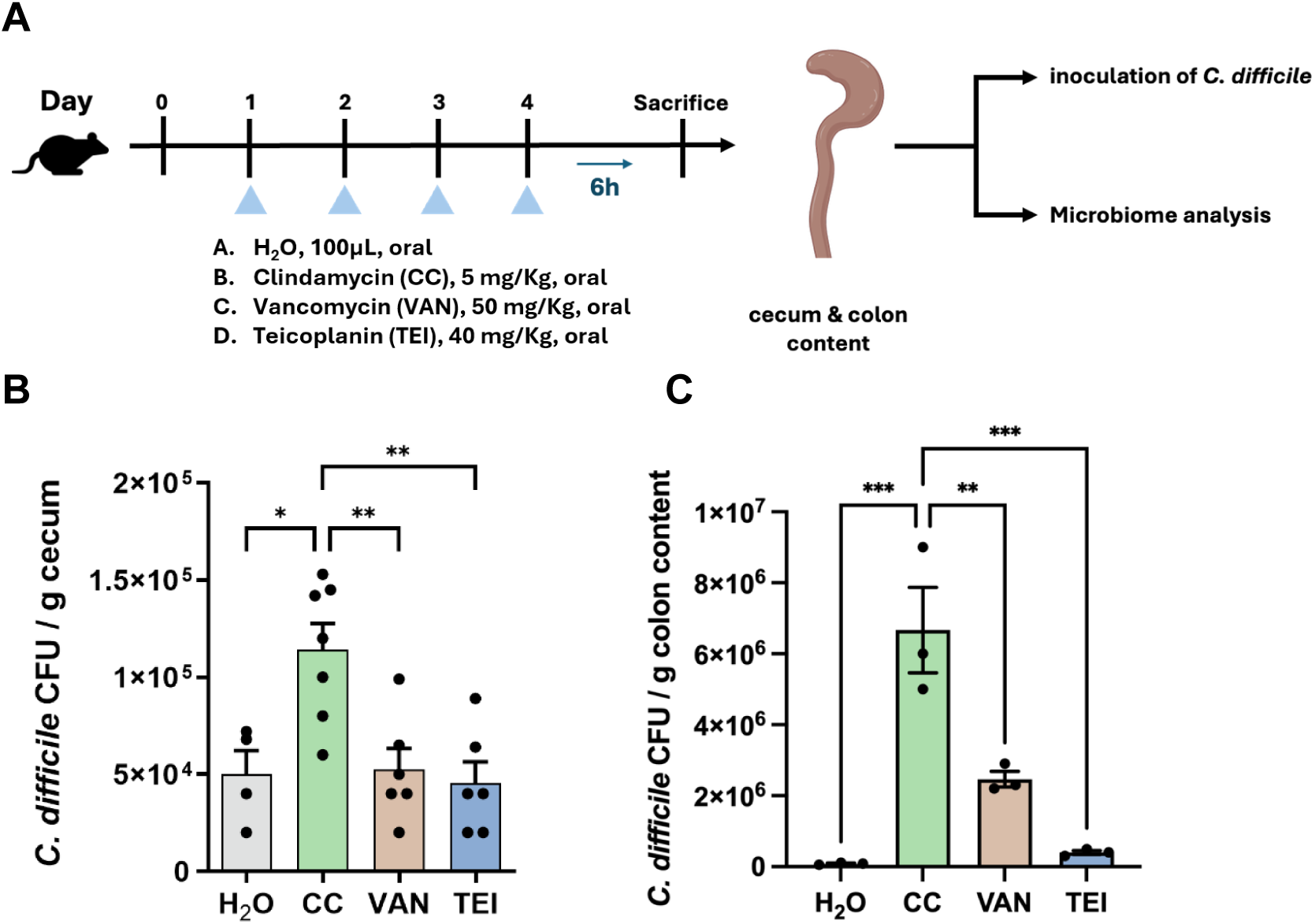
Effects of antibiotic treatments on *Clostridioides difficile* colonization in an *ex vivo* mouse model. (A) Schematic representation of the *ex vivo* mouse model, including antibiotic pretreatment with clindamycin (CC, 5 mg/kg), vancomycin (VAN, 50 mg/kg), or teicoplanin (TEI, 40 mg/kg), cecal and colon content collection, and C. difficile co-culture. (B) Colony-forming units (CFUs) of *C. difficile* in cecal content cultures, quantified by plate counting on cycloserine-cefoxitin-fructose agar (CCFA); H₂O (mouse number, n = 4), CC (n = 6), VAN (n = 6), and TEI (n = 6). (C) *C. difficile* CFUs in colonic content cultures, quantified by plate counting on CCFA; H₂O (n = 3), CC (n = 3), VAN (n = 3), and TEI (n = 3). Data were analyzed using one-way ANOVA. Asterisks (*) indicate statistically significant differences (\**P*< 0.05, \*\**P*< 0.01, \*\*\**P*< 0.001).

### TEI causes less alternation of gut microbiota composition and diversity

To investigate the microbiological basis underlying differential colonization resistance in the *ex vivo* model, gut microbiota composition was analyzed using full-length 16S rRNA gene sequencing (n = 3 for each group). Sequencing depth was sufficient across all samples (Figure 3A). Alpha diversity analyses demonstrated marked reduction in microbial richness following VAN and CC treatment. TEI-treated mice maintained significantly higher microbial richness (observed ASVs: TEI ∼45 *vs* VAN ∼18, *P* < 0.001; Margalef richness: TEI ∼4.7 *vs* VAN ∼2.2, *P* < 0.001; Menhinick richness: TEI ∼0.38 *vs* VAN ∼0.18, *P* < 0.001) and phylogenetic diversity (Faith’s PD: TEI ∼3.4 *vs* VAN ∼0.7, *P* < 0.01) compared to VAN-treated mice (Figures 3B, C, E; Figure S1A). Shannon and Simpson diversity did not differ significantly among treatment groups, whereas Pielou evenness was significantly higher in VAN- than in TEI-treated samples (Figure 3D, Figure S1A).

**Figure 3.**
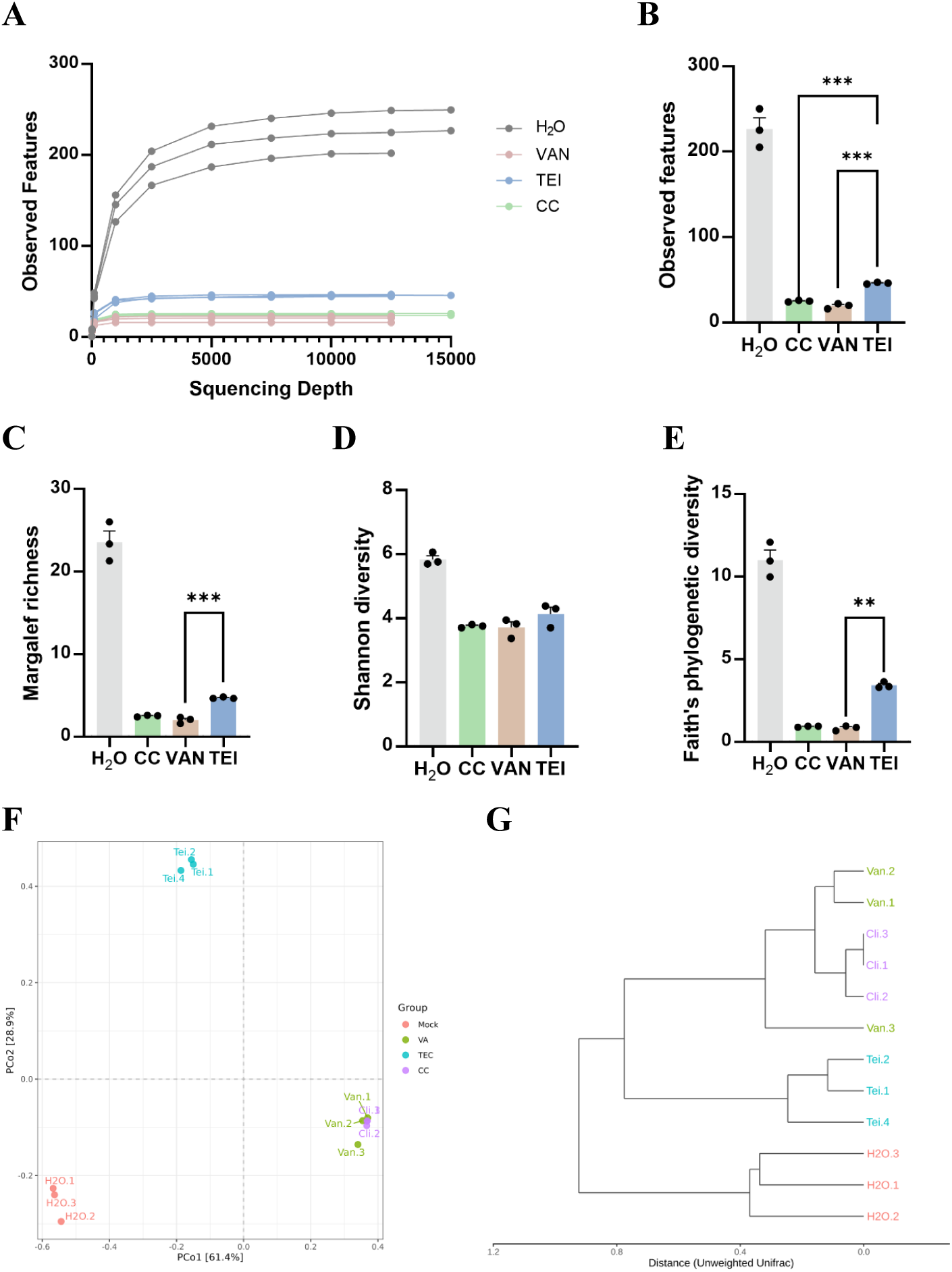
Effects of antibiotic treatments on gut microbiota diversity and community structure assessed by 16S rRNA sequencing in the *ex vivo* colonization resistance model (without *Clostridioides difficile* infection). (A) Rarefaction curve of observed features showing sequencing depth sufficiency across samples. (B) Observed feature counts reflecting microbial richness. (C) Margalef richness index among treatment groups. (D) Shannon diversity index measuring microbial diversity. (E) Faith’s phylogenetic diversity indicating overall phylogenetic richness. (F) PCoA based on UniFrac distances showing differences in microbiota community structure. (G) Unweighted UniFrac phylogenetic tree depicting relationships between microbiota compositions across different treatments. There were three mice in each group treated by H_2_O, clindamycin (CC), vancomycin (VAN), and teicoplanin (TEI). Data were analyzed using one-way ANOVA. Asterisks (*) indicate statistically significant differences (\**P* < 0.05, \*\**P* < 0.01, \*\*\**P* < 0.001).

Beta diversity analysis based on UniFrac distances revealed distinct clustering among treatment groups (Figure 3F). Microbial communities from TEI-treated mice clustered closer to those of control mice, whereas VAN- and CC-treated samples showed substantial divergence. PERMANOVA confirmed significant differences in overall community structure among groups (*P* = 0.001). Consistently, phylogenetic analysis demonstrated that the microbiota of TEI-treated mice more closely resembled that of controls, in comparison with that of VAN-treated mice (Figure 3G).

### Taxonomic composition reveals selective microbiota preservation with TEI

Analysis of taxonomic composition at the phylum level revealed differential effects of the two glycopeptide antibiotics. At baseline reflecting healthy murine gut microbiota, the gut microbiota was dominated by *Bacillota* (formerly *Firmicutes*) and *Bacteroidota* (formerly *Bacteroidetes*) phylum (Figure 4A). Following antibiotic treatment in the *ex vivo* model, *Bacteroidota* were almost entirely depleted by CC and VAN but were largely retained in TEI-treated mice (*P* < 0.001; Figure 4C), whereas *Bacillota* abundance did not differ significantly between H₂O- and VAN-treated mice and was lowest in the TEI group (Figure 4B); the net effect was a shift toward a *Bacillota*-dominated community after CC and VAN that was not seen with TEI. The abundance of *Akkermansia muciniphila* was better maintained in TEI-treated mice (Figure 4D). Species associated with gut health, including *Muribaculum* spp. and *Parabacteroides goldsteinii*, which have been linked to anti-inflammatory effects and protection against colitis (26, 27), were better maintained in TEI-treated mice (Figure S2). Heat map visualization demonstrated that VAN caused more extensive depletion of commensal bacteria, particularly the *Bacillota* member *Ligilactobacillus murinus* and the *Bacteroidota* members *Duncaniella freteri* and *D. muris* (Figure S2), as well as beneficial commensals such as *Muribaculum gordoncarteri* and *P. goldsteinii*, while TEI treatment showed a more selective antimicrobial pattern with relative preservation of these taxa.

**Figure 4.**
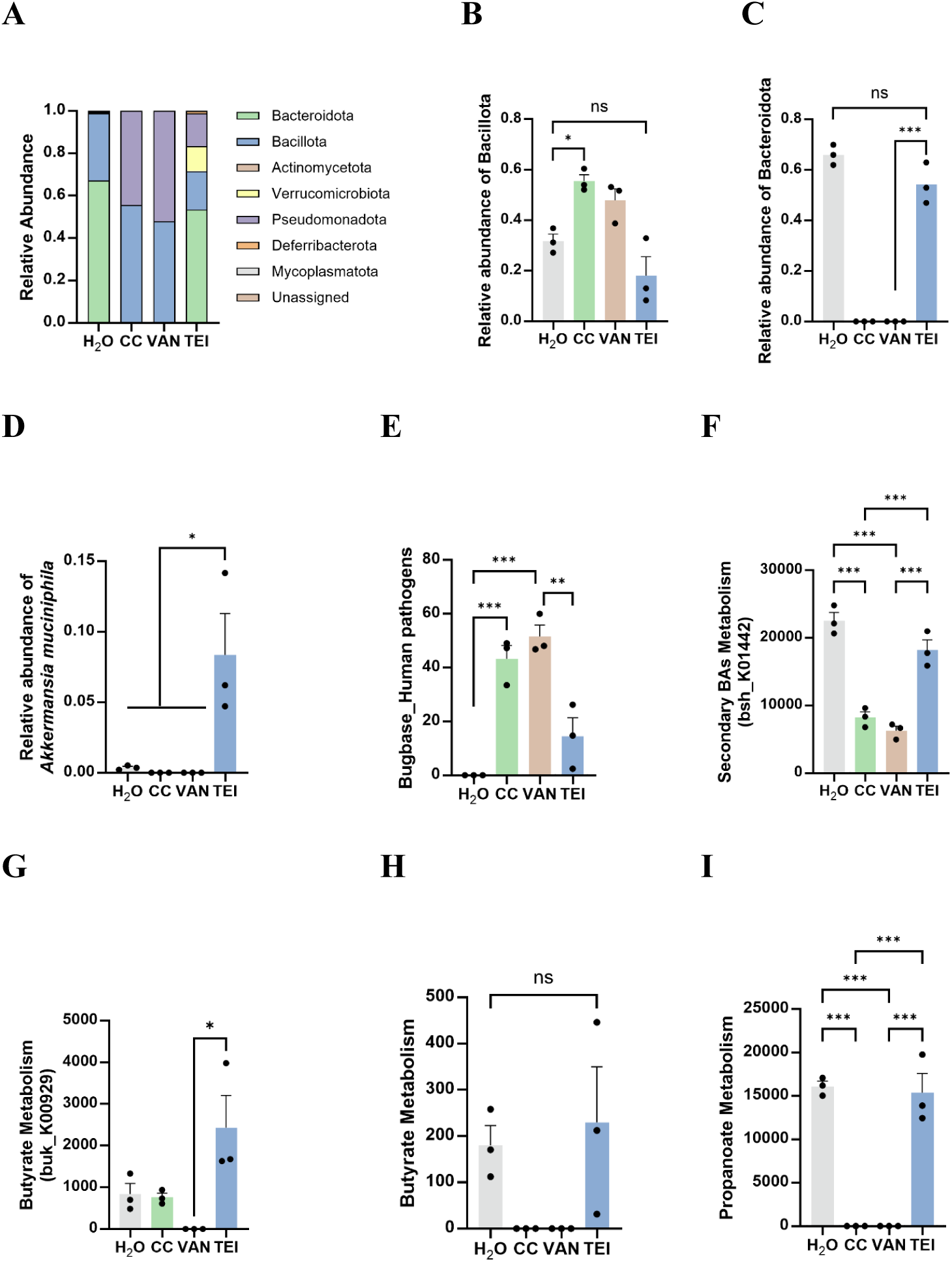
E**ffects of antibiotic treatments on gut microbiota composition and functional prediction based on 16S rRNA sequencing in the *ex vivo* colonization resistance model without *Clostridioides difficile* infection.** (A) Microbial composition at the phylum level after antibiotic treatments. (B) Relative abundance of Bacillota phylum. (C) Relative abundance of Bacteroidota phylum. (D) Relative abundance of *Akkermansia muciniphila*. (E) Pathogenic bacterial gene prediction based on 16s rRNA sequencing by Bugbase analysis (F) PICRUSt-predicted KEGG ortholog abundances for *bsh* genes. (G) PICRUSt-predicted KEGG ortholog abundances for butyrate kinase *buk* genes. (H) PICRUSt-predicted KEGG pathway analysis related to butyrate metabolism. (I) PICRUSt-predicted KEGG pathway analysis related to propionate metabolism. There were three mice in four experimental groups, including the H_2_O, clindamycin (CC), vancomycin (VAN), and teicoplanin (TEI) group. Data were analyzed using one-way ANOVA. Asterisks (*) indicate statistically significant differences (\**P* < 0.05, \*\**P* < 0.01, \*\*\**P* < 0.001).

### PICRUSt2 analysis predicts better preservation of metabolic functions associated with colonization resistance in TEI-treated mice

Functional pathway prediction using PICRUSt2 revealed that TEI treatment was associated with significantly better preservation of microbiota-associated metabolic features linked to colonization resistance. BugBase analysis demonstrated a markedly lower abundance of pathogenicity-associated gene features in TEI-treated mice compared to VAN-treated mice (∼15 vs ∼51, *P* < 0.01, Figure 4E), suggesting a more favorable microbial functional profile following TEI treatment.

The predicted abundance of genes involved in bile acid metabolism, including bile salt hydrolase (*bsh*), a key enzyme mediating the conversion of primary to secondary bile acids that inhibit *C. difficile* germination and growth, was significantly higher in TEI-treated mice than that in VAN-treated mice (∼18,000 *vs* ∼6,700, *P* < 0.001, Figure 4F). Similarly, genes related to short-chain fatty acid production, including butyrate kinase (*buk*, ∼2,200 *vs* ∼200, *P* < 0.05, Figure 4G), and KEGG pathways for propionate metabolism (∼15,000 *vs* ∼200, *P* < 0.001, Figure 4I) were significantly better maintained following TEI treatment, whereas butyrate metabolic pathway abundance did not differ significantly between groups (Figure 4H).

Taken together, these predicted functional differences, particularly in bile acid biotransformation and short-chain fatty acid production, are consistent with the greater suppression of *C. difficile* expansion observed in ex vivo assays (Figure 2) and provide a plausible biological rationale for the differential microbiome effects of TEI and VAN.

### TEI causes less alteration of gut microbiota diversity in mice with CDI

Sequencing depth was sufficient across all samples (Figure 5A). TEI-treated mice maintained significantly higher microbial richness (observed ASVs: TEI ∼29 *vs* VAN ∼19, *P* < 0.05; Margalef richness: TEI ∼3.0 *vs* VAN ∼2.1, *P* < 0.01; Menhinick richness: TEI ∼0.25 *vs* VAN ∼0.20, *P* < 0.05) than VAN-treated mice during active infection (Figures 5B–C; Figure S1B). In contrast, Shannon diversity and Faith’s phylogenetic diversity did not differ significantly among groups (Figures 5D–E), and Simpson diversity and Pielou evenness were likewise comparable across groups (Figure S1B). Beta diversity analysis confirmed distinct clustering of TEI-treated mice closer to Mock controls, whereas VAN-treated samples showed greater divergence (Figure 5F–G, PERMANOVA *P* = 0.001).

**Figure 5.**
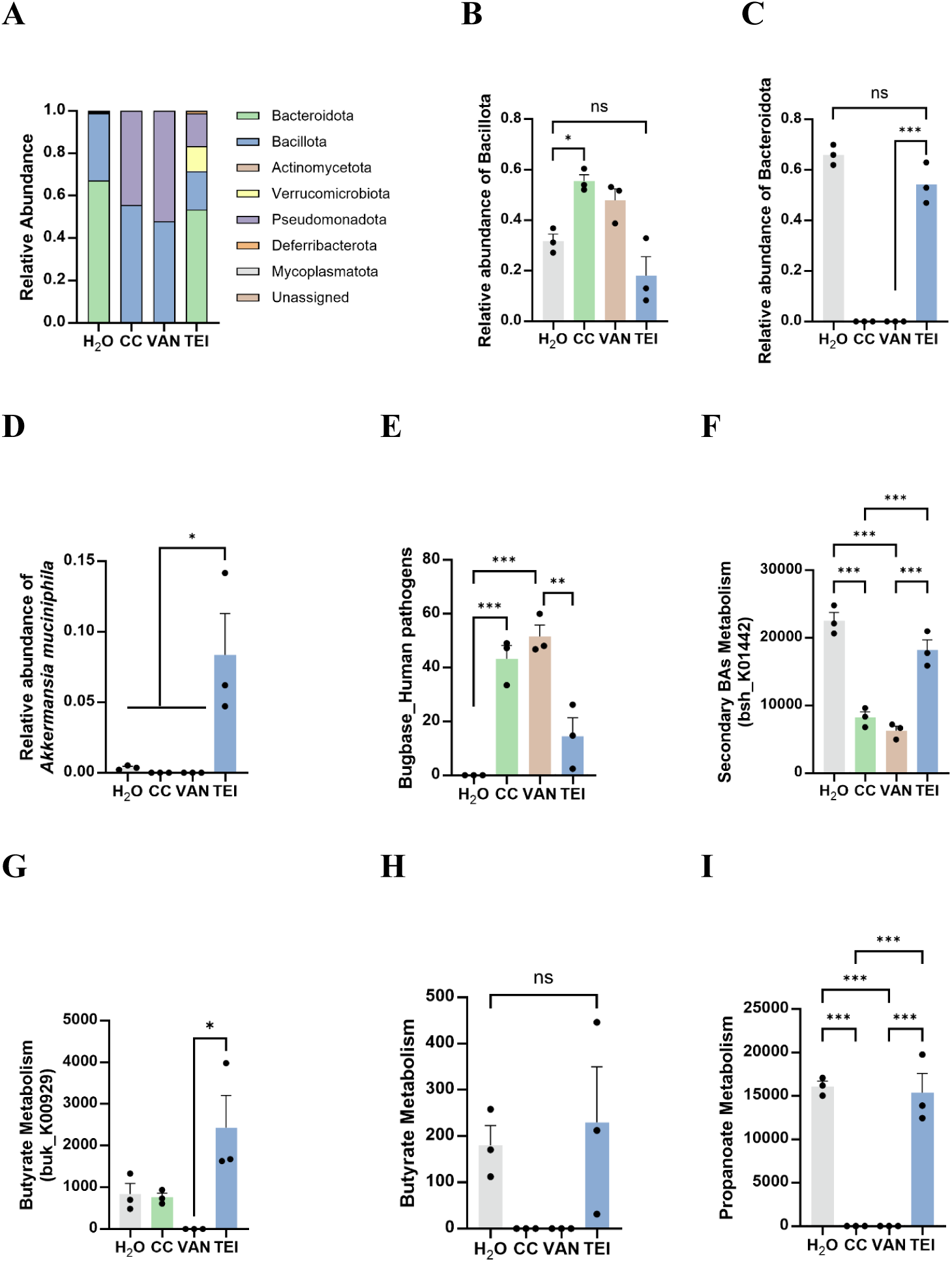
Effects of antibiotic treatments on gut microbiota diversity and community structure assessed by 16S rRNA sequencing in the murine model of *Clostridioides difficile* infection (CDI). (A) Rarefaction curve of observed features showing sequencing depth sufficiency across samples. (B) Observed feature counts reflecting microbial richness. (C) Margalef richness index among treatment groups. (D) Shannon diversity index measuring microbial diversity. (E) Faith’s phylogenetic diversity indicating overall phylogenetic richness. (F) PCoA based on UniFrac distances showing differences in microbiota community structure. (G) Unweighted UniFrac phylogenetic tree depicting relationships between microbiota compositions across different experimental groups, including the mock (control without CDI, n = 4), CDI (infection control without treatment, n = 4), vancomycin-treated (VAN, n = 3), and teicoplanin-treated (TEI, n = 3) group. Data were analyzed using one-way ANOVA among the CDI, VAN, and TEI groups. Asterisks (*) indicate statistically significant differences (\**P* < 0.05, ** *P* < 0.01, \*\*\**P* < 0.001).

### Taxonomic composition reveals selective microbiota preservation with TEI in mice with CDI

At the phylum level, VAN-treated mice exhibited a markedly elevated *Bacillota* to *Bacteroidota* ratio (∼430) compared to TEI-treated mice (∼25, *P* < 0.05), indicating greater dysbiosis (Figures 6A–B). The relative abundance of *Bacillota* was higher in VAN- than in TEI-treated mice (Figure 6C), whereas *Bacteroidota* abundance was most severely reduced in the VAN group (Figure 6D); together these changes account for the elevated ratio. The relative abundance of *Enterococcaceae* was significantly higher in VAN-treated mice than in TEI-treated mice (Figure 6F,*P* < 0.01), whereas *C. difficile* abundance was significantly reduced relative to untreated CDI mice in the TEI group but not in the VAN group (Figure 6E). Species-level heatmap analysis confirmed that VAN caused more extensive depletion of beneficial commensals, while TEI showed a more selective antimicrobial pattern, with notably lower abundance of *Enterococcus gallinarum* in TEI-treated mice (Figure S3).

**Figure 6.**
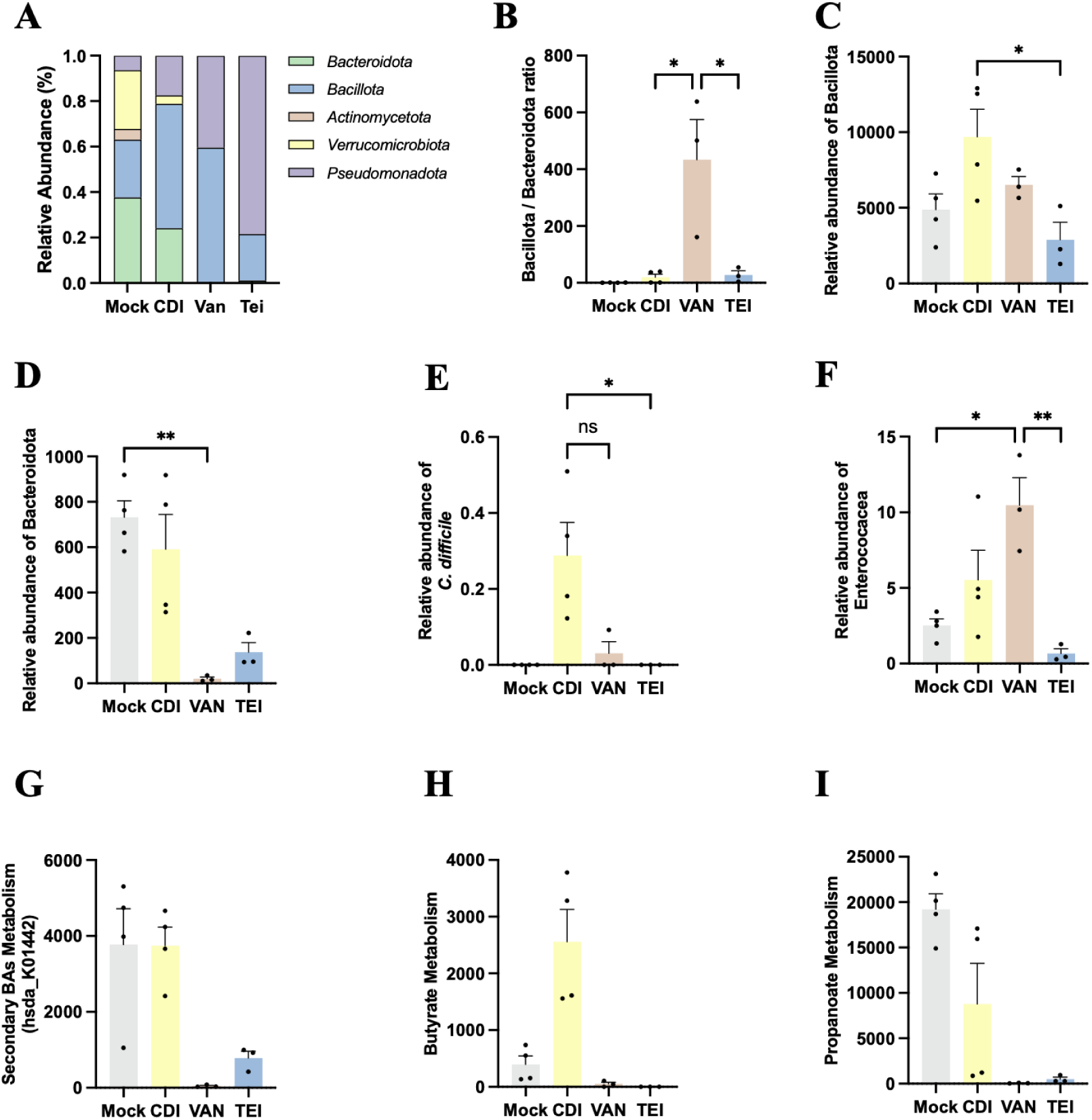
Effects of antibiotic treatments on gut microbiota composition and functional prediction based on 16S rRNA sequencing in the mouse model of *Clostridioides difficile* infection (CDI). (A) Microbial composition at the phylum level at 72 hours after infection. (B) The Bacillota/Bacteroidota ratio across treatment groups. (C) Relative abundance of Bacillota phylum. (D) Relative abundance of Bacteroidota phylum. (E) Relative abundance of *C. difficile*. (F) Relative abundance of *Enterococcaceae* (G) PICRUSt-predicted KEGG ortholog abundances for *hsda* gene. (H) PICRUSt-predicted KEGG pathway analysis related to butyrate metabolism. (I) PICRUSt-predicted KEGG pathway analysis related to propionate metabolism. Experimental groups included the mock (control without CDI, n = 4), CDI (infection control without treatment, n = 4), vancomycin-treated (VAN, n = 3), and teicoplanin-treated (TEI, n = 3) group. Data were analyzed using one-way ANOVA among the CDI, VAN, and TEI groups. Asterisks (*) indicate statistically significant differences (\**P* < 0.05, ** *P* < 0.01, \*\*\**P* < 0.001).

### TEI better preserves metabolic functions in mice with CDI

Functional pathway prediction during active infection suggested that both VAN and TEI substantially reduced bile acid (*hsda* gene) metabolic capacity compared to Mock controls (Figure 6G), and that short-chain fatty acid–related pathways were likewise diminished (Figures 6H–I). Predicted propionate metabolism remained numerically higher in TEI- than in VAN-treated mice, whereas predicted butyrate metabolism was negligible in both treatment groups. No statistical comparisons are shown for these panels, so these observations are descriptive only and are reported alongside the functional differences seen in the *ex vivo* model (Figures 4G–I).

## DISCUSSION

Our findings suggest that TEI provides acute therapeutic efficacy comparable to VAN while causing less disruption of gut microbiota diversity and composition, consistent with previous clinical studies reporting superior sustained symptomatic cure with TEI compared to VAN (28). These results support the potential of TEI as a microbiome-sparing therapeutic option for CDI, though the clinical implications of the observed microbiome differences warrant further investigation in recurrence models.

The dissociation between richness- and evenness-based diversity indices merits comment. Observed ASVs, Margalef richness, and, in the *ex vivo* model, Faith’s phylogenetic diversity distinguished TEI from VAN, whereas Shannon, Simpson, and Pielou indices did not; Pielou evenness was in fact higher after VAN. This pattern is expected when an antibiotic eliminates most taxa while leaving the survivors in comparable proportions, since evenness-based indices are insensitive to, and may even rise with, the loss of low-abundance members. Richness-based metrics are therefore the more informative descriptors of glycopeptide-associated microbiota loss in this setting, and the absence of significant Shannon differences should not be read as evidence of comparable community integrity.

The predicted preservation of bile salt hydrolase genes and short-chain fatty acid–related pathways is notable, as bile acid transformation and short-chain fatty acid production are well-recognized microbiota-mediated mechanisms contributing to colonization resistance against *C. difficile* (29–32). Consistent with these predictions, cecal contents from TEI-treated mice exhibited significantly greater resistance to *C. difficile* expansion in *ex vivo* assays compared with VAN-treated samples, providing functional support for microbiome preservation observed by sequencing. The differential impact of TEI and VAN on gut microbiota may be related to their distinct pharmacological properties. Although both are glycopeptide antibiotics, TEI possesses substantially greater lipophilicity than VAN (33, 34), a difference that may alter its distribution between the intestinal lumen and the overlying mucus layer and hence its impact on mucosa-associated commensals. Additionally, subtle differences in activity against specific gut commensals may contribute to the differential microbiome effects of TEI and VAN, although this requires further investigations.

While fidaxomicin has demonstrated superior microbiome preservation compared to VAN, its high cost in Taiwan (200 mg twice daily for 10 days, ∼40,000 NTD per course) limits accessibility in many healthcare settings, compared with VAN (125 mg four times daily for 10 days, ∼4,000 NTD per course) and TEI (100–200 mg twice daily for 10 days, ∼6,000 NTD per course). TEI provides a middle-ground option that combines improved microbiome outcomes with reasonable cost-effectiveness, making it a viable option for broader implementation in CDI treatment protocols.

An important observation in our study is the significant enrichment of *Enterococcaceae* in VAN-treated mice with CDI. Oral VAN is minimally absorbed from the gastrointestinal tract, resulting in high intraluminal concentrations that exert intense selective pressure on Gram-positive gut commensals, creating a permissive environment for the expansion of *Enterococcus* species, including those capable of acquiring high-level vancomycin resistance (*vanA*/*vanB* determinants) (35). Intestinal colonization of vancomycin-resistant *Enterococcus* (VRE) can be persistent and predispose to invasive infections in immunocompromised hosts. In contrast, TEI-treated mice maintained significantly lower *Enterococcaceae* abundance, and notably TEI retains *in vitro* activity against most *vanB*-type VRE. This differential impact on enterococcal burden may represent an ecological advantage of TEI over VAN, particularly in settings with high endemic VRE prevalence (36).

The superior preservation of *Akkermansia muciniphila* in TEI-treated mice likely reflects indirect ecological mechanisms rather than direct antibiotic action, as this Gram-negative mucin-degrading bacterium is intrinsically resistant to glycopeptide antibiotics. As noted above, TEI and VAN differ substantially in lipophilicity (33, 34). By better preserving Gram-positive communities co-inhabiting the mucus layer, TEI may maintain the ecological microenvironment upon which *A. muciniphila* depends. Given its established roles in mucosal barrier integrity, goblet cell function, and immune modulation (37–39), preservation of this organism may contribute to the greater suppression of *C. difficile* expansion observed in TEI-treated mice. However, this scenario remains speculative and warrants direct pharmacokinetic investigation.

Several limitations of the present study should be acknowledged. First, this study focused on the acute three-day treatment phase and did not include post-treatment follow-up for CDI recurrence or toxin activity assessment; validation in a recurrence or rechallenge model would be required to establish whether the observed microbiome differences translate into reduced recurrence risk. Second, microbiome sequencing cohorts were small (n = 3–4 per group), constrained by institutional animal care guidelines and sequencing costs, which limits the statistical robustness of taxon-level comparisons. Third, microbiome functional features were inferred from PICRUSt2 predictions based on 16S rRNA gene data rather than directly measured; targeted metabolomic analyses of bile acids or short-chain fatty acids were not performed, and more comprehensive functional characterization would require shotgun metagenomic or metabolomic approaches. Fourth, colonization resistance assays were performed using a single toxigenic *C. difficile* strain; extension to clinically relevant epidemic ribotypes would strengthen generalizability. Finally, a fidaxomicin comparator arm was not included, and the magnitude of TEI’s microbiome-sparing effect relative to fidaxomicin remains to be determined.

## CONCLUSIONS

In this murine model of CDI, TEI demonstrated acute therapeutic efficacy comparable to VAN while causing less disruption of gut microbiota diversity, composition, and predicted metabolic functions. These exploratory findings support TEI as a candidate microbiome-sparing therapeutic option for CDI and highlight the need for future studies incorporating recurrence models and direct metabolomic validation.

## ACKNOWLEDGMENTS

We thank Prof. Dena Lyras (Monash University, Australia) for kindly providing the *C. difficile* strain JIK 8284 used in this study. We acknowledge the technical support provided by the Laboratory Animal Center at National Cheng Kung University.

## AUTHOR CONTRIBUTIONS

MJL and CST contributed equally to this work. Conceptualization: PJT, YST, WCK. Investigation: MJL, CST, YHL, YCW. Formal analysis: MJL, CST. Resources / histopathological evaluation: CTL. Methodology and clinical interpretation: YPH, WCK. Supervision: PJT, YST, WCK. Writing – original draft: MJL, CST. Writing – review and editing: PJT, YST, WCK, YPH. All authors have read and approved the final manuscript.

## SUPPLEMENTAL MATERIAL

**Figure S1. Additional alpha diversity metrics of the gut microbiota in the *ex vivo* colonization resistance model and the murine model of *Clostridioides difficile* infection (CDI).**

(A) Menhinick richness, Simpson diversity, and Pielou evenness in the *ex vivo* model; there were three mice in each group treated by H2O, clindamycin (CC), vancomycin (VAN), and teicoplanin (TEI). (B) Menhinick richness, Simpson diversity, and Pielou evenness in the murine CDI model; experimental groups included the mock (control without CDI, n = 4), CDI (infection control without treatment, n = 4), vancomycin-treated (VAN, n = 3), and teicoplanin-treated (TEI, n = 3) group. Richness-based indices are shown alongside evenness-based indices to illustrate that antibiotic-associated community loss was captured by richness rather than by evenness. Data were analyzed using one-way ANOVA. Asterisks (*) indicate statistically significant differences (\**P* < 0.05, \*\**P* < 0.01, \*\*\**P* < 0.001).

**Figure S2. Heatmap of microbiome relative abundance at the species level in the ex vivo colonization resistance model without *Clostridioides difficile* infection.**

The upper panel displays species that were reduced across all antibiotic-treated groups. The middle panel highlights species diminished specifically in the clindamycin and vancomycin groups. The lower panel shows species that were enriched in the vancomycin group. There were three mice in four experimental groups, including the H_2_O, clindamycin (CC), vancomycin (VAN), and teicoplanin (TEI) group.

**Figure S3. Heatmap of microbiome relative abundance at the species level in the mouse model of Clostridioides difficile infection (CDI).**

There were four experimental groups, including the mock (control without CDI, n = 4), CDI (infection control without treatment, n = 4), vancomycin-treated (VAN, n = 3), and teicoplanin-treated (TEI, n = 3) group. The upper panel displays species that were reduced across the infected mice without and with antibiotic therapy. The middle panel highlights species diminished specifically in the VAN and TEI group. The lower panel shows species that were enriched in the CDI and VAN group.

