## Supplemental material for "Teicoplanin demonstrates comparable acute efficacy to vancomycin while better preserving gut microbiota in a murine model of *Clostridioides difficile* infection"

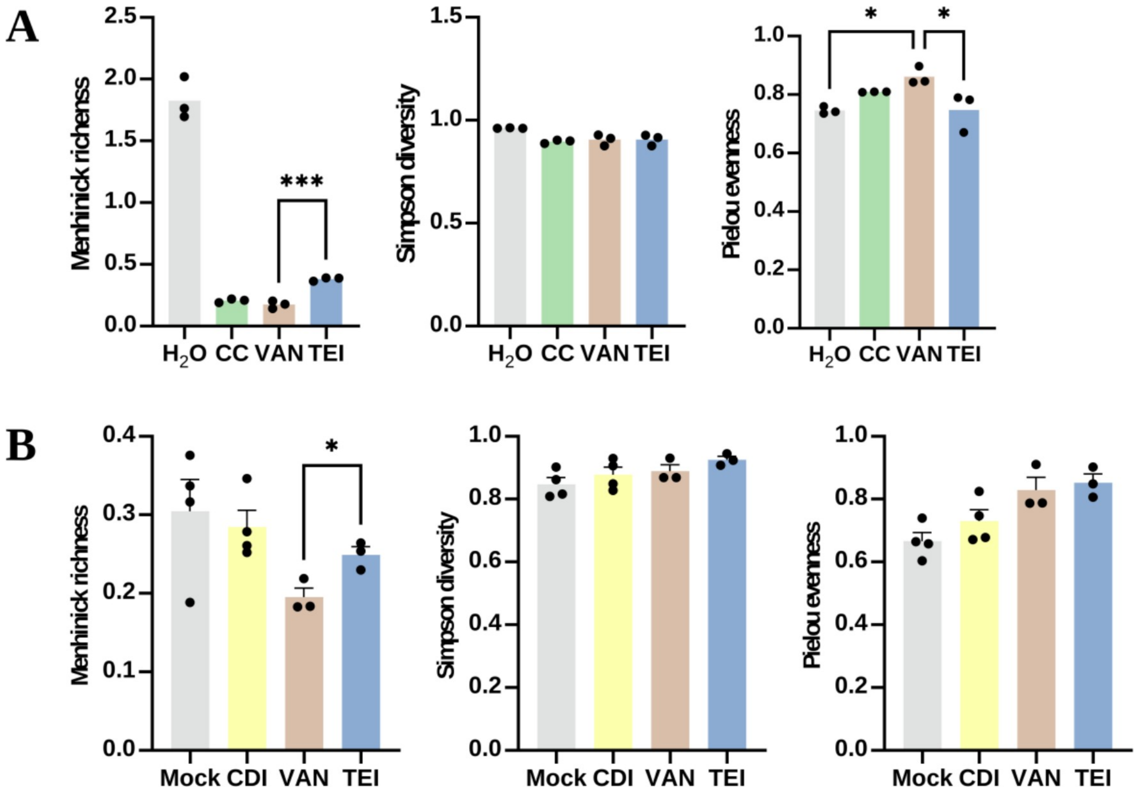


**Figure S1.** Additional alpha diversity metrics of the gut microbiota in the *ex vivo* colonization resistance model and the murine model of *Clostridioides difficile* infection (CDI). (A) Menhinick richness, Simpson diversity, and Pielou evenness in the *ex vivo* model; there were three mice in each group treated by H2O, clindamycin (CC), vancomycin (VAN), and teicoplanin (TEI). (B) Menhinick richness, Simpson diversity, and Pielou evenness in the murine CDI model; experimental groups included the mock (control without CDI, $n = 4$), CDI (infection control without treatment, $n = 4$), vancomycin-treated (VAN, $n = 3$), and teicoplanin-treated (TEI, $n = 3$) group. Richness-based indices are shown alongside evenness-based indices to illustrate that antibiotic-associated community loss was captured by richness rather than by evenness. Data were analyzed using one-way ANOVA. Asterisks (*) indicate statistically significant differences (*$P < 0.05$, **$P < 0.01$, ***$P < 0.001$).

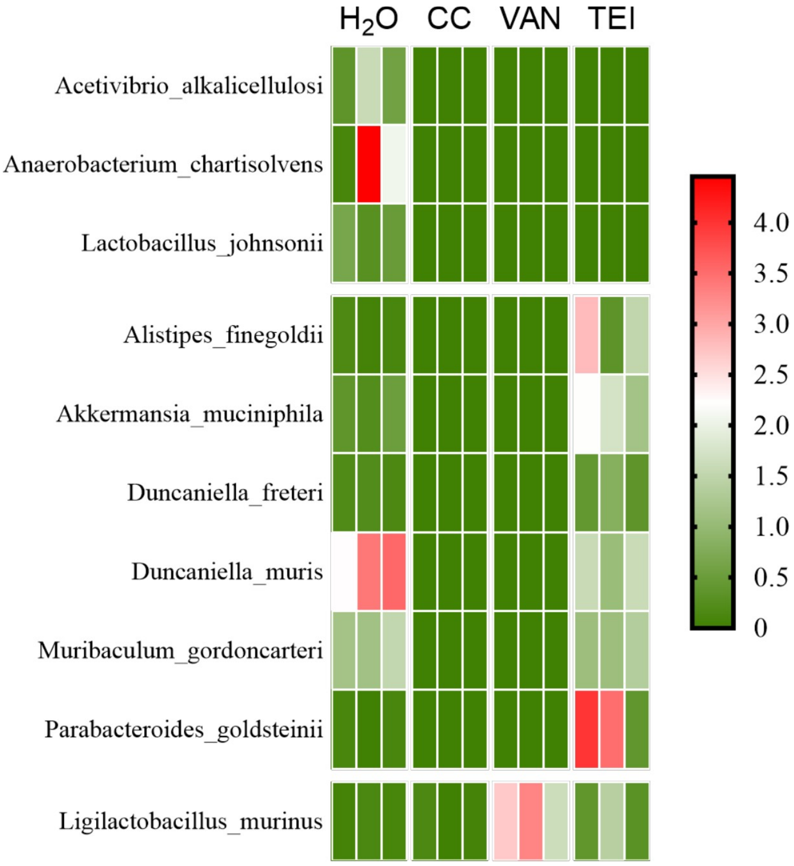



**Figure S2.** Heatmap of microbiome relative abundance at the species level in the *ex vivo* colonization resistance model without *Clostridioides difficile* infection. The upper panel displays species that were reduced across all antibiotic-treated groups. The middle panel highlights species diminished specifically in the clindamycin and vancomycin groups. The lower panel shows species that were enriched in the vancomycin group. There were three mice in four experimental groups, including the H2O, clindamycin (CC), vancomycin (VAN), and teicoplanin (TEI) group.

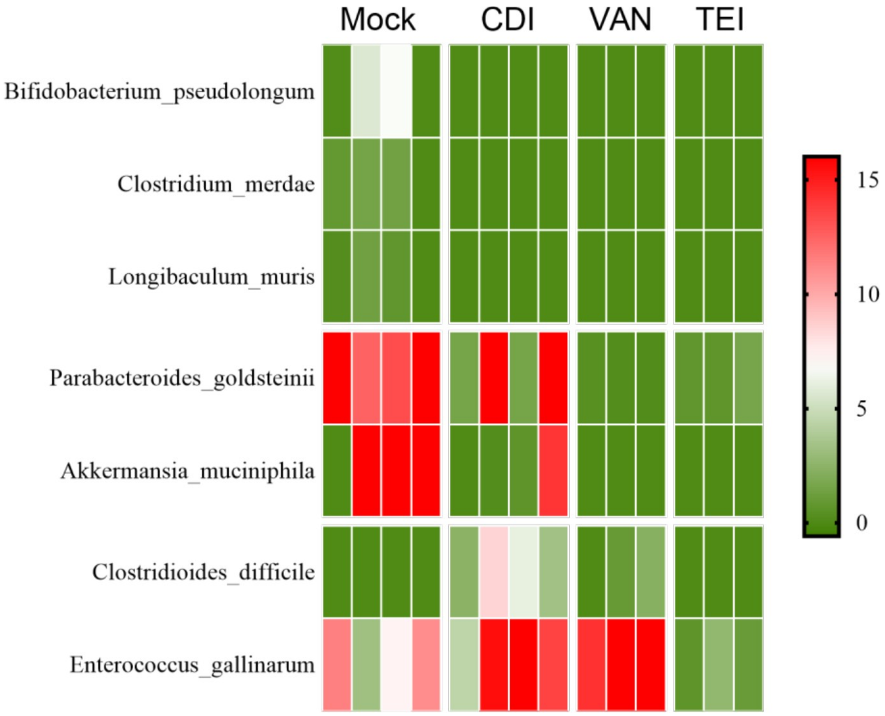



**Figure S3.** Heatmap of microbiome relative abundance at the species level in the mouse model of *Clostridioides difficile* infection (CDI). There were four experimental groups, including the mock (control without CDI, n = 4), CDI (infection control without treatment, n = 4), vancomycin-treated (VAN, n = 3), and teicoplanin-treated (TEI, n = 3) group. The upper panel displays species that were reduced across the infected mice without and with antibiotic therapy. The middle panel highlights species diminished specifically in the VAN and TEI group. The lower panel shows species that were enriched in the CDI and VAN group.
